# A computational framework for identifying cancer patients genomically predisposed to acquire specific actionable events

**DOI:** 10.64898/2026.12.18.775209

**Authors:** Andreas Lösch, Daniel Böhme, Y. Linda Hu, Stefan Hansch, Simon Pfahler, William Cross, Rainer Spang

## Abstract

Genomic profiling is increasingly used in clinical cancer care, where the presence or absence of somatic alterations informs prognosis and treatment decisions. Genomic testing is often performed once per patient, providing a static snapshot of a cancer genome that continues to evolve over time. A key unanswered question is whether a patient’s current genomic profile can inform which genomic events are likely to arise subsequently. Here, we used computational cancer progression models to estimate patient-specific risks for genomic events that are not yet present. We trained cancer-type-specific Mutual Hazard Networks on more than 15,000 primary tumour profiles from five major solid cancer types (breast, colorectal, lung, pancreas, and prostate) from the MSK-CHORD dataset. Forward simulation yielded risk scores that reflect how likely an absent event is to emerge soon, relative to other patients. These risk scores were associated with genomic alterations observed later in metastases and with subclonal events masked from clonal-only genomic profiles. Finally, we focused on actionable events that indicate clinical outcome in general or in association with specific treatments. We show that in 11 of 20 testable cases the risk score for acquiring a specific genomic event was associated with overall clinical outcome. Further, in 4 of 30 cases, genomic event risk was associated with clinical outcome after a specific treatment. Cancer progression models might therefore transform a static genomic profile into a forecast of future actionable genomic states.

**Author summary:** Cancer care clinicians test patients for the presence or absence of specific genomic alterations because their status matters for prognosis and treatment decisions. Although it is known that the cancer genome evolves, these tests are often performed only once. Here, we propose a method to estimate the risk for specific genomic events for individual cancer patients, based on their initial test results and a computational cancer progression model. We show that absent events that were assigned high risk scores more often manifested in subsequently sampled metastases. Further, we show that high risk estimates tended to identify events temporarily hidden from the model. On the MSK-CHORD dataset, we tested a variety of (putative) associations between genomic events and clinical outcomes and found that groups of high-risk patients often show similar outcomes as patients actually carrying the event.

## Introduction

Cancer genomic profiling by Next-Generation-Sequencing is becoming increasingly prevalent in routine oncology, at least in high-income countries [1, 2]. Knowledge of the presence or absence of specific genomic alterations supports diagnosis, prognosis, and treatment decision-making. Such tests are usually performed once, often early in a patient’s clinical history. However, it has been established that the cancer genome evolves over time [3], as genomic instability fuels additional genomic changes [4, 5]. In fact, recent studies have shown that in some cancers, repeat testing can detect newly acquired alterations and that those are often clinically actionable [6, 7].

This ongoing acquisition of genetic changes is governed by evolutionary forces. Although some have fundamentally random dynamics, such as mutational processes or genetic drift, selection is deterministic and therefore of a generally predictable nature [8]. This is clearly evidenced by the non-random distribution of mutations across cancer driver genes [9] and the evolutionary dependencies detectable between different driver alterations [10, 11].

These statistical patterns in the presence and absence of specific genetic changes can be exploited by computational cancer progression models (CPMs) with the goal of quantifying and extrapolating the process of genomic cancer progression [12, 13]. Many variants and implementations of such models exist, but most have in common that they operate on large, binary cross-sectional cancer genomics data, i.e., where each one of many patients is represented by one genomic profile, detailing the presence or absence of a fixed set of possible genetic alterations [14]. These events are typically defined as single-nucleotide variants (SNVs) or copy number alterations (CNAs) affecting specific genes. CPMs learn the statistical relationships between such events from data and represent them in models from which extrapolations about the history and future of the data-generating process, i.e., cancer genomic progression, can be made. For instance, observation Mutual Hazard Networks (oMHNs) have been trained on the most common SNVs and CNAs of thousands of lung cancers, and encode that a patient which tested positive for mutations in *KRAS* and *KEAP1* will likely acquire additional mutations in e.g., *STK11* but not *EGFR* [15, 16].

Simulation studies, which provide a known ground truth, have assessed how well CPMs predict cancer evolution [17–19]. Accurate long-term predictions were possible, but only under restrictive conditions, such as single-peaked fitness landscapes, strong-selection/weak-mutation dynamics and large samples. The studies point to more tractable goals - estimating how predictable evolution is rather than predicting specific paths [17, 18] or predicting only the near future for individual observed genotypes [19] - and call for routine stability checks [17, 19]. They also analysed real-world data, but because true progression paths in patients were unknown, accuracy could be assessed only through simulation. Whether such predictions have translational value remains an open question.

In this study, we focus on the application of oMHNs to generate risk scores for genomic events which were originally tested as absent. Firstly, we trained comprehensive oMHNs for the five major solid cancer types present in the Memorial Sloan Kettering clinicogenomic, harmonized oncologic real-world dataset (MSK-CHORD) [20], representing the dependencies between up to 80 mutations, CNAs and structural variants affecting commonly altered cancer genes. We used these models to derive patient-specific scores that estimate how fast an absent event of interest will manifest, relative to other patients which were tested without the event. Through bootstrapping analyses, we quantified the stability of scores, i.e., how much they varied when re-training the models on bootstrapped data. We compared primary tumour genomic profiles to their metastastic counterparts as well as clonal-only genomic profiles to their complete subclonal counterparts, to analyse if estimated risks correlate with additionally present alterations in related profiles. Lastly, for established, literature-derived associations between event presence and clinical outcome, we asked whether among event-absent patients, the estimated risk for acquiring the event showed similar associations with overall survival.

## Results

### Event risk derivation from Mutual Hazard Networks

There are hundreds of genes in which driver alterations have been linked to the development and treatment response of cancer [9, 21, 22]. However, individual cancers are usually observed with only few of these genomic events present [23]. Since cancer genomes evolve over time, an open question is whether future genomic events can be anticipated from an observed genomic profile. Many dependencies between driver alterations are known; for example it has been shown that mutations in *STK11* confer selective advantages specifically in lung cancers with *KRAS* - and/or *KEAP1* - mutated backgrounds [11, 24, 25]. Accordingly, high co-occurrence between these events has been observed [26]. Considering a group of patients which were all observed without *STK11* mutations, one may thus consider patients with specific genomic profiles (e.g., containing mutations in *KRAS* and/or *KEAP1* ) at higher risk for acquiring *STK11* mutations in the future than others.

Observation Mutual Hazard Networks (oMHNs) provide a principled method to quantify and extrapolate such dependencies on a large scale. They are interpretable machine-learning models which can be trained on large datasets of patient genomic profiles in which the presence or absence of genomic events are detailed (see Methods, Mutual Hazard Networks and [15]). They learn pairwise relationships between genomic events, i.e., how events that are already present in a patient’s profile promote or suppress the accumulation rates of other events yet missing. After training, this knowledge can be used to extrapolate how an observed genomic profile is expected to progress further.

Here, we condense such model extrapolations into a risk score *r*_*i****x***_, defined for one absent event *i* in one patient’s genomic profile ***x***. Specifically, by comprehensive, repeated forward simulation, we obtain for each patient’s profile ***x*** a distribution of model timepoints *T*_*i****x***_ at which a missing event *i* is expected to accumulate. Comparing ***x*** to a set of reference profiles *P*_*i*_ also not carrying event *i*, we then define risk scores *r*_*ix*_ as

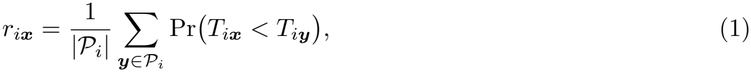

i.e., the model-encoded probability that patient ***x*** acquires event *i* before reference patients that were also observed without *i* (for details on calculation, see Methods, Deriving risk scores from oMHNs). This score approaches 1 if a patient’s risk is unusually high, approaches 0 vice versa and is 0.5 when neutral compared to reference patients. Herein, we use as reference *P*_*i*_ the profiles from all other patients not carrying event *i* within a given dataset. When scoring each patient this way, the mean score for any event *i* is by construction 0.5. We define a high-risk category for scores *r ≥* 2*/*3.

We applied this scoring to primary tumour genomic profiles of 15,836 patients from the MSK-CHORD dataset [20]: We trained one oMHN model for each of the five major cancer types (breast, colorectal, non-small cell lung, pancreas, prostate), each containing 62-80 genomic events which were present or absent in individual patient profiles (see Fig 1A and Method sections Compiling genomic event data and oMHN cross-validation and training). The overall percentage of any event being present was 10.1%, largely depending on cancer type and event class. For example, colorectal cancer had the highest event presence per individual profile (mean 9.5 out of 62 events present per patient), and amplification events were generally more frequent than mutation events (17.5% and 5.7% respectively, across all cancer types).

**Fig 1.**
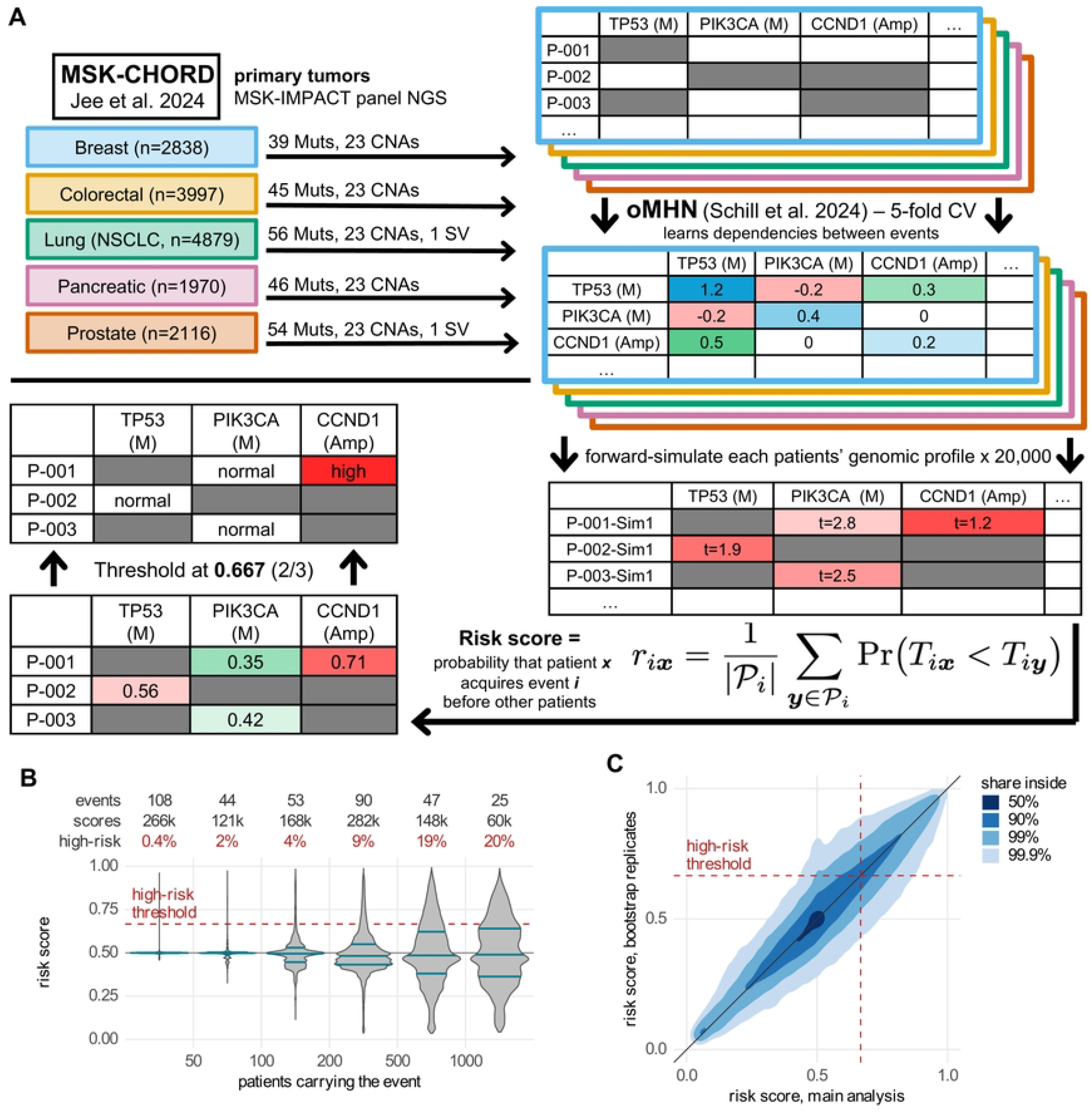
Deriving event risks from Mutual Hazard Networks on MSK-CHORD data. A: flowchart of genomic profile cohort assembly, oMHN model training and subsequent derivation of risk scores. Model parameters, simulated timepoints and risk scores show example values. B: risk score distributions across event occurrence bins. Violin plots show risk score distributions (y-axis) for events within the bins determined by count of patients which carried the respective event in the respective cancer type (x-axis). The above table counts how many events and individual risk scores contribute to each bin, and the share of high-risk scores among them. The horizontal blue lines indicate the median and quartiles per bin. C: Density plot of risk scores from the main analysis (x-axis) against risk scores obtained from retrained models on bootstrapped data (y-axis). Each main risk score is compared to 10 paired replicate risk scores. The contour lines mark in different shades of blue the densest regions encompassing 50%, 90%, 99% and 99.9% of comparisons, respectively.

Across all patients, events were absent a total of 1,045,921 times (89.9%). For each such absent event, we derived one risk score. 59.5% of all risk scores were within [0.45, 0.55], and 7.3% of all risk scores reached the high-risk threshold of *≥* 2*/*3. Generally, risk scores for more frequent events tended to deviate more from 0.5 for individual patients (see Fig 1B). Returning to the example of *STK11* mutations in lung cancer, among patients without the event, *EGFR*-mutated patients were assigned a generally low risk score (mean *r* = 0.33), with *KRAS* -mutated patients showing increased risk (mean *r* = 0.69), and a particularly high-risk group of patients with mutations in *KRAS* and *KEAP1* as well as deletions in *STK11* itself (mean *r* = 0.79).

We next quantified the reproducibility of risk scores by re-sampling the original data. Specifically, we bootstrapped each dataset 10 times, re-trained a model on each bootstrapped dataset and re-derived all risk scores on the new models (see Fig 1C and Methods, oMHN cross-validation and training). We found that the re-derived scores matched the original scores well overall, with a median root mean squared deviation (RMSD) of 0.0204 (median across all instances of absent events, interquartile range 0.0074 *−* 0.0345).

High/normal-risk labels flipped in 2.3% of all comparisons, largely confined to the interval around the high-risk threshold of *≥* 2*/*3: In the (0.617, 0.717] bin, flip rate across comparisons was 29.2%.

### Event risks correlate with event gains in related genomic profiles

We sought to test whether high event risks would correlate with actual event gains in future samples from the same patient. Across the five cancer types analysed herein, we identified 990 patients that had subsequently sampled metastases in the American Association for Cancer Research Genomics, Evidence, Neoplasia, Information, Exchange (AACR GENIE) dataset [27, 28] (see Fig 2A, and Methods, Identifying paired samples in AACR GENIE data). The primary tumours of these patients had a total of 79,865 absent events which were gained in paired metastatic samples at an overall rate of 6.4%. Using mixed-effects logistic regression, we asked whether risk scores from patient’s primary tumours would indicate which absent events would be gained in the paired metastases (see Fig 2C). We adjusted for other important factors potentially associated with genomic progression, such as an event’s overall frequency (for details, see Methods, Fitting logistic regression models on absent event outcomes). We found that after adjustment, high-risk absent events had 1.39-fold odds of being gained in metastases than normal-risk absent events (conditional OR 1.39, 95% CI 1.27 *−* 1.54, *p <* 0.001). When using the continuous score encoding instead of high/normal-risk labels, we found that per 0.1 of risk score, events were gained with 1.18-fold odds (conditional OR per 0.1 of score 1.18, 95% CI 1.15 *−* 1.21, *p <* 0.001).

**Fig 2.**
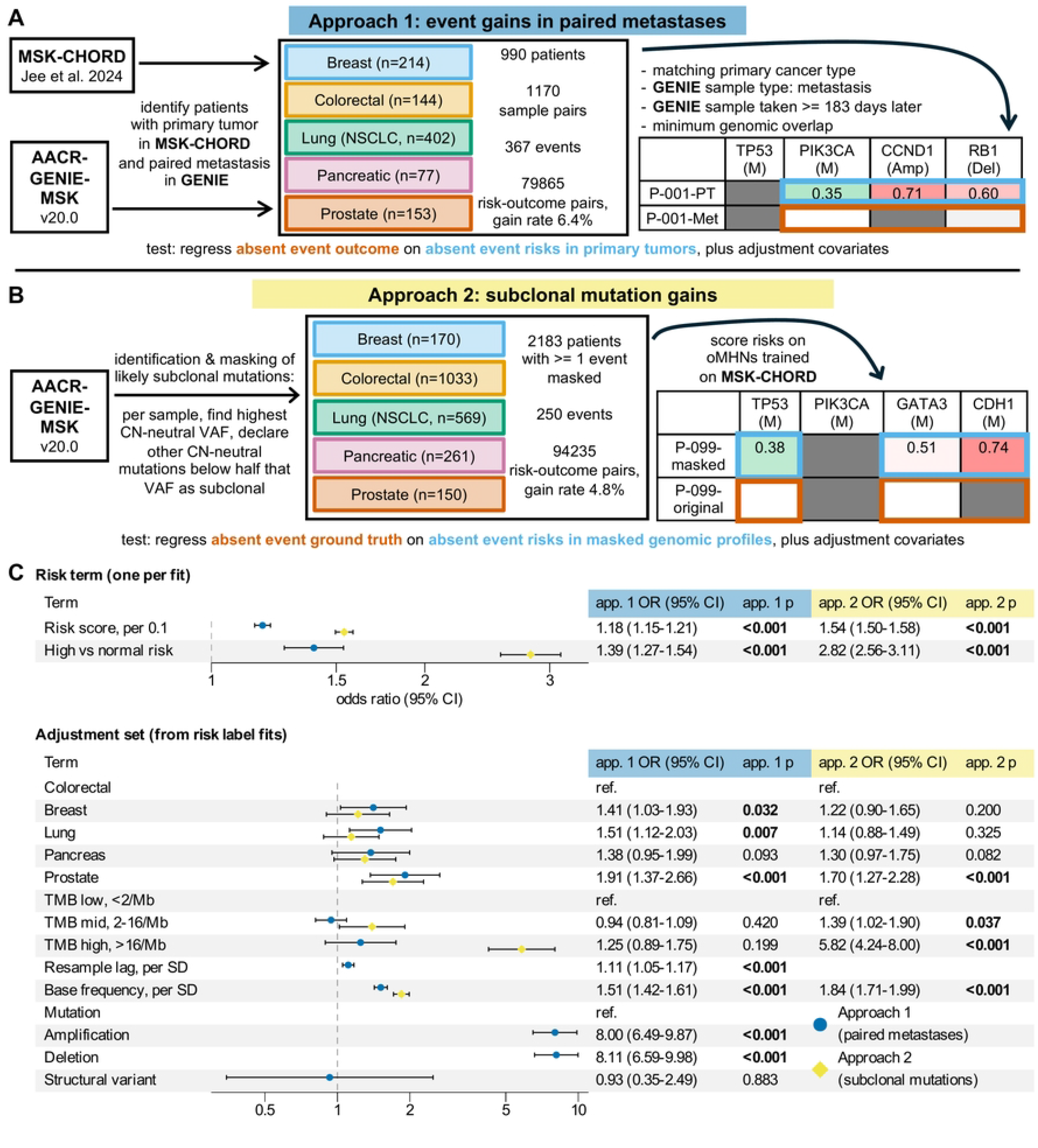
Event risks correlate with event gains in related genomic profiles. A: flowchart for the analysis of event gains in paired metastases. Risk scores show example values. B: flowchart for the analysis of temporarily masked subclonal mutations. Risk scores show example values. C: forest plots alongside tables showing conditional odds ratios from mixed-effects logistic regression models. Conditional odds ratios are shown visually (forest plots) and numerically (tables), alongside corresponding 95% confidence intervals and Wald p-values. P-values *<* 0.05 are printed in bold. Blue points and the first column pair correspond to approach 1 (paired metastases) whereas yellow points and the second column pair correspond to approach 2 (subclonal mutations). The top section shows odds ratios for the risk term, which was included either as continuous score (top row) or as categorical labels (bottom row), i.e., showing odds ratios from two models fit on the same data per approach. The bottom section, with separate x-axis, shows odds ratios for adjustment covariates, taken from the fit using categorical risk labels for each approach.

In a second approach, we asked whether event risks from genomic profiles representing earlier progression states would indicate events of later genomic progression. In general, mutations which appear at higher Variant Allele Frequencies (VAFs) in tumour samples are more likely to be clonal events, i.e., alterations that are shared by most cancer cells and manifested relatively early in a tumour’s history [29]. Conversely, variants at lower VAFs are more likely to be private to tumour subclones and presumably manifested later in a tumour’s history compared to clonal events. To create artificial clonal-only profiles, we first identified primary tumour samples from 2,183 patients in AACR GENIE [27, 28] that were not included in MSK-CHORD, matching the five cancer types analysed herein (see Fig 2B). From their true genomic profiles, we temporarily masked a total of 4,548 mutation events at low VAFs which were likely subclonal (for details, see Methods, Masking of likely subclonal mutation events on AACR GENIE data). After masking, these clonal-only profiles had a total of 94,235 absent events which we risk-scored using the original oMHN models. With mixed-effects logistic regression models we then asked whether high risk scores would indicate those events which were actually present as likely subclonal mutations in the true profiles. Indeed we found that after adjustment, high-risk absent events were at 2.82-fold odds of being actually present in the true profiles (see Fig 2C, conditional OR 2.82, 95% CI 2.56 *−* 3.11, *p <* 0.001). Again, swapping the high/normal-risk labels for the continuous score encoding reproduced the association, with risk scores being at 1.54-fold odds of corresponding to truly present subclonal mutations for each 0.1 unit of score (conditional OR per 0.1 of score 1.54, 95% CI 1.50 *−* 1.58, *p <* 0.001).

For both approaches, we repeated these regression fits with alternative modeling choices, such as within-patient score centering and relaxed cohort inclusion criteria. Effect sizes changed moderately, with all analyses showing significant effects in the expected direction for the risk score coefficients (see Section 1 in S1 Text).

As additional supplementary analyses for both approaches, we tested whether associations would hold for individual events. For events with sufficiently variable risk scores and outcome data to support a fit, we repeated the above analyses on the respective data subsets and adjusted for multiple testing. We found that expected associations held for a subset of events: 5 of 96 and 10 of 46 events with *q <* 0.05 for approach 1 and 2, respectively. Inverse effect directions were overall uncommon and never reached *q <* 0.05 in either approach (see Section 2 in S1 Text).

### Event risks are associated with clinical outcome

We next investigated whether the model-derived genomic risk estimates were associated with clinical outcomes. Specifically, we asked whether patients with a high estimated risk of acquiring an alteration showed clinical associations similar to those observed in patients who already carried that alteration. We examined two types of associations: prognostic associations with overall survival and predictive associations with outcomes after specific treatments.

We used evidence statements (EIDs) collected in the Clinical Interpretation of Variants in Cancer (CIViC) knowledgebase to identify candidate associations for evaluation in MSK-CHORD [30, 31]. Of 215 potentially evaluable evidence statements, 50 met the criteria for analysis, comprising 20 prognostic and 30 treatment-associated hypotheses. The selection criteria and statistical analyses are described in Methods, Sections Clinical data preparation and Survival analysis.

As example for a prognostic association, we analysed *SMAD4* loss in pancreatic cancer (CIViC EID1412). In a 2009 retrospective clinical study of 65 patients, *SMAD4* loss was associated with worse outcomes [32]. In our pancreatic cancer progression model, *SMAD4* loss was represented by mutation or deletion of the respective gene, and multiple other events promoted or suppressed risk for either alteration (see Fig 3A). In 1,423 patients, we asked whether event status was associated with overall survival after sequencing (see Fig 3B). Indeed, after adjustment for important covariates such as stage at diagnosis, we found that both the presence of the event (HR 1.43, *q <* 0.001), as well as being at high oMHN risk for it (HR 1.70, *q* = 0.027) were associated with worse overall survival. Re-evaluating the association only on patients negative for the event, the continuous risk score was similarly associated with worse outcome (HR per 0.1 of score 1.37, *q <* 0.001).

**Fig 3.**
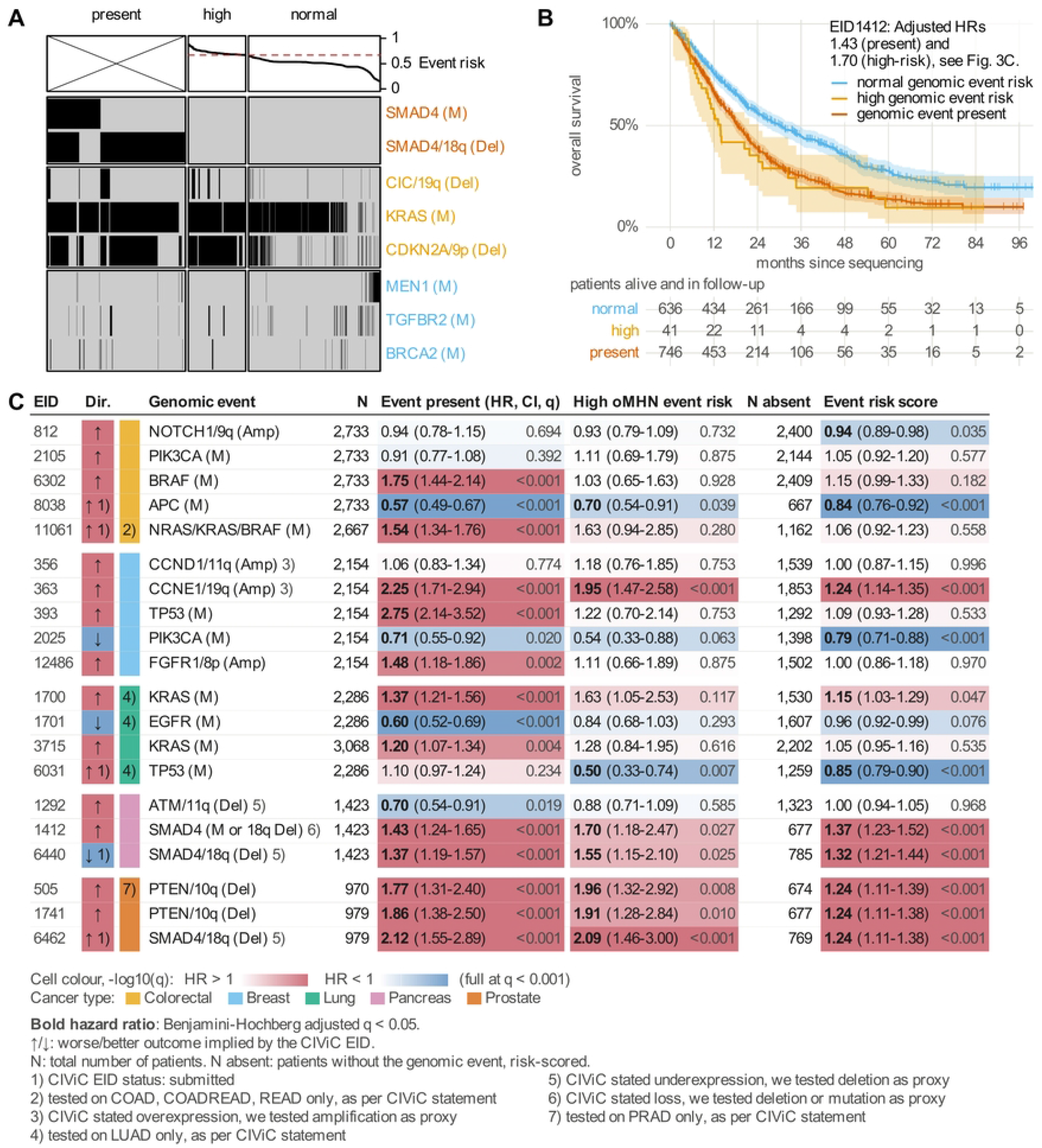
Event risks are associated with clinical outcome. A: Oncoplot for 1,971 pancreatic cancer patients, showing the presence (black cells) and absence (grey cells) of *SMAD4* mutations, deletions and other oMHN events with respective dependencies (rows). Each patient’s partial genomic profile is shown in one column, with the corresponding risk score for *SMAD4* mutation or deletion in the above panel. The red dashed line in the above panel marks the high-risk threshold which stratified patients into groups. The center rows (light-orange labels) show selected events which promote the respective risk score within oMHN, whereas the bottom rows (blue labels) show selected events which suppress the risk score. Note that for readability, columns for the high event risk group of 51 patients were given 8 times the width of other columns. Columns were sorted by descending risk score for patients without the event and otherwise according to default ComplexHeatmap oncoprint sorting [33]. B: Kaplan-Meier plot showing raw overall survival of 1,423 pancreatic cancer patients, stratified by event status and genomic event risk score groups. The text box in the upper right shows the associated hazard ratios obtained from multivariate-adjusted Cox regression with normal genomic event risk as reference group. Bands show pointwise 95% confidence intervals. C: Prognostic CIViC evidence items (EIDs) tested on overall survival in MSK-CHORD, grouped by cancer type. Hazard ratios (HR) with 95% confidence intervals (CI) come from adjusted Cox models. Event present: patients with the genomic event, compared to patients without it at normal oMHN event risk (score below 2/3). High oMHN event risk: patients without the event whose score is at least 2*/*3, compared to the same reference. Event risk score: HR per 0.1 increase in the score, among patients without the event. q: Benjamini-Hochberg adjusted p-value.

In the same fashion, we analysed 19 other prognostic associations from various cancer types and molecular contexts. In 9 of 20 cases, event presence and a high continous risk score showed a significant effect in the same direction (see Fig 3C). In 7 cases, only event presence showed a significant effect, and in 2 further cases, only the risk score did. Interestingly, these effect directions were sometimes opposite of what the original CIViC EID implied.

Further, we investigated whether genomic event risks were associated with outcomes after specific treatments. Previous studies have identified genomic alterations associated with sensitivity or resistance to particular therapies. We asked whether patients without such an alteration, but with a high oMHN risk of acquiring it, also showed evidence of a corresponding treatment-associated outcome. For these analyses, we included treatment status as a time-dependent covariate in Cox regression as well as an interaction term, allowing us to estimate the different treatment effects in patients stratified by genomic alteration and risk status (details described in Methods, Survival analysis) [34, 35].

One example concerned *RB1* loss and palbociclib treatment, a *CDK4/6* inhibitor, in breast cancer (CIViC EID1535). A 2010 experimental study on breast cancer cell lines linked *RB1* loss to resistance to *CDK4/6* inhibition [36]. Our analysis included 2,032 patients with breast cancer, of whom 615 had *RB1* mutated or deleted, and 117 contributed palbociclib-treated follow-up time. In this cohort, palbociclib treatment itself was associated with worse survival (HR for normal-risk patients 1.64, 95% CI 1.05 *−* 2.56), presumably reflecting that palbociclib was often started in advanced disease. However, among patients without *RB1* mutations or deletions, the effect of palbociclib significantly worsened with increasing oMHN event risk (interaction HR 1.56 per 0.1 of risk score, 95% CI 1.15-2.12, *q* = 0.015). A similar trend towards worse treatment benefit was found for patients actually carrying the genomic events, albeit nonsignificant (interaction HR 1.22, 95% CI 0.63 *−* 2.38, *p* = 0.56, *q* = 0.69). We repeated this analysis in modified contexts, for instance restricting the cohort to *HER2*-positive, *HR*-negative patients, or using progression-free survival as outcome endpoint instead. All analyses showed similarly strong interaction relationships between genomic event risk and treatment effect (see Section 3 in S1 Text).

Using the same methodology, we analysed 29 additional treatment-associated hypotheses from various contexts. In 21 of 30 cases, neither presence of the genomic event nor oMHN risk for it was significantly associated with differential treatment benefit (see Section 4 in S1 Text). Event presence showed a significant interaction effect in 7 cases, oMHN risk for the event in 4 cases, overlapping in two cases with the same effect direction. In approximately half the cases, these significant effect directions were contrary to what the initial literature-derived hypothesis suggested.

Taken together, these findings suggest that model-derived genomic event risks were sometimes associated with overall clinical outcomes, similar to trends observed for patients actually carrying particular genomic events. There were also instances of differential survival patterns following specific treatments for patients with high estimated genomic risks. However, the limited number of such associations, the observational nature of treatment allocation, and the small number of treated patients meant that these results remained exploratory.

## Discussion

The presence of specific genomic alterations informs prognosis and treatment decisions in precision oncology. Could a high estimated risk of an alteration also be informative when the alteration itself is not detected? This question is relevant because sequencing captures only a snapshot of a tumour’s genomic composition. Alterations may be present in unsampled subclones or emerge during subsequent tumour evolution. If the emergence of an alteration depends on the tumour’s observed genomic background, patients without that alteration but predisposing genomic profiles might share clinically relevant characteristics with patients already carrying it. Our study investigated this possibility by estimating patient-specific genomic risks and examining their associations with genomic and clinical outcomes.

Our analyses provide initial support for this concept: Among prognostic hypotheses, patients without an event of interest but at high estimated risk frequently showed associations in the same direction as patients carrying the event. We further identified treatment-associated survival patterns suggesting that genomic event risk may sometimes capture information relevant to treatment response. For example, breast cancer patients without an *RB1* deletion but at high predicted risk for it showed an association with poorer survival following palbociclib treatment, consistent with the expected consequences of *RB1* loss [36]. Such findings suggest that genomic risk scores may distinguish clinically relevant subgroups among patients who would otherwise be stratified together.

The interpretation of these associations requires an important distinction: A genomic event may be associated with prognosis or treatment response without being the direct cause of the observed outcome. Similarly, a high estimated risk may identify a broader genomic or molecular context associated with survival, rather than an alteration that will necessarily emerge and subsequently influence the disease. Generally, a biomarker can be clinically informative without being causally responsible for the outcome it is linked to. For treatment selection, however, the distinction is more consequential. An association between estimated genomic risk and survival following treatment does not establish that administering or withholding that treatment would improve outcomes in patients grouped by genomic risk. Such causal conclusions require clinical studies designed to estimate treatment benefit, ideally with prospective validation and randomised treatment comparisons.

Along these lines, note that the interpretation of our findings is complicated by differences between the evidence underlying CIViC’s assertions and the observational patient cohorts of MSK-CHORD. CIViC draws on studies with heterogeneous designs and patient populations, as well as preclinical studies, and MSK-CHORD is a retrospective clinical cohort rather than a controlled treatment study. Differences in disease severity, treatment history, molecular characteristics, and clinical decision-making may therefore influence the observed survival associations. Indeed, associations reported in CIViC were not consistently reproduced in MSK-CHORD even for patients carrying the alteration of interest: in only 13 of 20 prognostic and four of 30 treatment-associated hypotheses did event presence show a statistically significant association in the expected direction, with other associations pointing in the opposite direction.

Further, our models were trained on primary tumour profiles, many obtained before systemic treatment (in MSK-CHORD, 84% of primary tumour samples were acquired before the patient received any recorded drug treatment at MSK). The resulting scores thus primarily reflect genomic dependencies learned from these tumours rather than the evolutionary consequences of clinical interventions. Surgical removal of the primary tumour changes which cancer cell populations remain relevant, while systemic treatments can substantially alter the selective advantages of particular genomic alterations. Accordingly, the scores should be understood as estimates of background genomic risk, not as predictions of alteration acquisition under specific treatment regimens.

At the same time, learning from predominantly untreated tumours may be advantageous when the objective is to characterise genomic predisposition independently of treatment-induced selection. Models trained predominantly on post-treatment samples could instead associate resistance alterations with genomic profiles characteristic of patients receiving particular treatments. Our clinical outcome analyses excluded patients who had already received the treatment of interest before sampling. Future studies incorporating longitudinal genomic and treatment data may be able to distinguish background evolutionary tendencies from treatment-induced changes in alteration risk. Encouragingly, recent efforts within the CPM community have focused on explicitly modeling treatment interventions [37].

Another important consideration is that this study operates on binary genomic profiles, obtained from single-sample panel sequencing. Such profiles summarize the sampled tumour region as a whole and do not represent internal subclonal heterogeneity of the entire cancer. Thus, our method does not explicitly model evolutionary phenomena such as intratumour heterogeneity or subclonal competition [12]. Instead, we aim to understand and extrapolate changes in the set of alterations detectable as present or absent in bulk tumour samples over time. As a consequence, our risk scores are no explicit predictions about specific cellular genotypes or subclones fixating in the future - they rather indicate which additional binary events the model expects in future genomic profiles. However, our results suggest that this simplified representation retains information valuable for patient stratification.

For evaluating whether estimated genomic risks correspond to the subsequent acquisition of alterations, longitudinal genomic profiles of the same tumours would provide the most direct evidence. At present, sufficiently large longitudinal datasets for systematically evaluating many genomic alterations across cancer types remain scarce. We therefore relied on two indirect validation approaches for which substantially larger datasets were available: paired primary and metastatic tumour samples, and subclonal mutations that were masked from the observed genomic profiles. In both analyses, absent alterations assigned higher estimated risks were more likely to be detected, either in subsequently sampled metastases or among masked subclonal mutations. These findings support the ability of oMHN’s risk scores to identify genomic backgrounds associated with emergent alterations not yet present in the input profile, despite the limitations of both approaches: A metastatic lesion is not necessarily a direct descendant of the sampled primary tumour, and its evolutionary history may have diverged considerably before sampling [38]. Moreover, metastatic tumours experience different selective pressures from primary tumours [16, 39]. Consistent with the potential importance of these differences, the association between estimated risk and subsequently detected alterations was stronger in a supplementary analysis that also included subsequent primary or unspecified sample types (see Section 1.1 in S1 Text). Similarly, masking mutations at low VAFs approximates an earlier genomic state but cannot reconstruct the actual evolutionary history of a tumour. Thus, although neither approach directly establishes when or how a particular alteration was acquired, both provide evidence that estimated genomic risks contain information about alterations not detected in the original profile.

Our findings therefore suggest a potential extension of genomic profiling beyond the alterations currently detected in a tumour. Estimated genomic event risks were associated with event gains in related samples and, in selected clinical contexts, with survival patterns resembling those observed or expected for alteration presence. Whether these associations can improve prognostic assessment or identify patients who benefit from particular treatments remains to be established. Independent validation and dedicated clinical studies will be necessary before estimated genomic risks can become a basis for treatment decisions.

## Methods

### Mutual Hazard Networks

Mutual Hazard Networks (MHNs) were originally introduced by Schill et al. [40] and are implemented as Python package [41]. For a set of events *ℰ*, a tumour genomic profile is represented as vector ***x*** *∈ S* := *{*0, 1*}*^|*ℰ*|^ where *x*_*i*_ = 1 denotes the presence of the *i*-th event and *x*_*i*_ = 0 its absence. In an MHN, starting with the event-free state **0** *∈ S*, events accumulate irreversibly and one after another. For a state ***x*** *∈ S* with *x*_*i*_ = 0 we denote by ***x***_+*i*_ the same state with *x*_*i*_ = 1 and assign to each such pair of states a transition rate 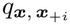*i* given by

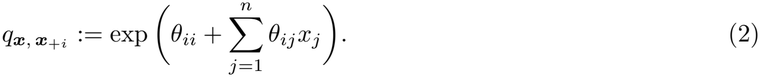

Here, *θ*_*ii*_ is the logarithmic base rate of event *i* and *θ*_*ij*_ is the logarithmic effect of event *j* on event *i* where *θ*_*ij*_ *>* 0 is interpreted as a promoting effect and *θ*_*ij*_ *<* 0 as a suppressing effect. We collect all transition rates in the transition rate matrix *Q ∈* ℝ^|*S*|*×*|*S*|^ which is filled on the diagonals with values such that columns sum to zero and zeros in the remaining entries. Thus, the transition rate matrix *Q* together with the initial distribution ***p***_**0**_ = (1, 0, …, 0) *∈* ℝ^|*S*|^ constitutes a continuous-time Markov chain which is fully determined by the matrix *θ ∈* ℝ^|*ℰ*|*×*|*ℰ*|^ given by the logarithmic base rates and effects (*θ*_*ij*_)_1*≤i,j≤*|*ℰ*|_. This matrix is called an MHN [40].

To overcome an observation bias of cross-sectional cancer genomic datasets, MHNs were extended in [15] by adding the logarithmic observation rates *ω ∈* ℝ^|*ℰ*|^ where *ω*_*i*_ denotes the logarithmic effect of event *i* on the observation of the tumour. This special form of MHN is called observational Mutual Hazard Networks (oMHN).

To learn an oMHN given cross-sectional tumour data *P*, one tries to maximize the maximum likelihood estimate

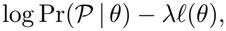

where *λ >* 0 is a regularisation parameter and *l* a penalty function preventing overfitting.

### Deriving risk scores from oMHNs

A trained oMHN’s transition rate matrix *Q* induces for any possible state ***x*** *∈ S* with a missing event *i* a distribution of points in model time *T*_*i****x***_ when *i* is expected to arrive. This distribution is not trivially calculated directly, instead we approximate it by repeated simulations using builtin functions from the `mhn` python package [41]. The used simulation algorithm relies on the Gillespie algorithm [42] for continuous-time Markov chains.

To derive risk scores for event *i* for a genomic profile ***x*** after oMHN training, we simulated ***x*** forward in time 20,000 times starting from its observed state until all events accumulated. We then collected the accumulation times of each missing event *i* yielding an approximation 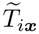 of the distribution *T*_*i****x***_. We repeated this process for all patients without *i*, assigning the same approximative distribution for patients with the same genomic profile. Then, we applied formula (1) once to each individual patient without *i*, using all other patients without *i* as reference, thus obtaining risk scores *r*_*i*_ for all patients without *i*. This procedure straightforwardly extends to the case where not the accumulation of one specific event is of interest, but the first accumulation of one event from a given set. In other words, it can be applied to scenarios where e.g., a group of patients has no mutations in either *BRAF* or *NRAS*, and the question is about the risk for either event to accumulate. In this case, to obtain 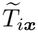, we query each simulation for the earliest of all timepoints where any one of a set of absent events accumulated.

In a secondary use case, we derived risk scores for artificial clonal-only genomic profiles (see Results, Event risks correlate with event gains in related genomic profiles). These profiles weren’t part of the data used to train the oMHN models. Here, for a given event *i*, we applied formula (1) once to each artificial clonal-only genomic profile without *i*, using all other patients without *i* from the corresponding original training dataset as fixed reference *P*_*i*_.

### Compiling genomic event data

We obtained genomic data from the Memorial Sloan Kettering clinicogenomic, harmonized oncologic real-world dataset (MSK-CHORD) [20] through cBioPortal [43]. Generally, we only considered genomic data of the 341 genes that were assayed by the original MSK-IMPACT panel and all subsequent versions [44].

Mutation events (“M” suffix) were defined per gene, so that any SNV or INDEL mapped to a specific HUGO Gene Nomenclature Committee (HGNC) symbol [45] constituted a present event in a given MSK-IMPACT sample. From that definition we excluded non-coding variant classes, specifically variants annotated as “Silent”, “5’UTR”, “3’UTR”, “5’Flank”, “3’Flank”, “Intron”, “IGR”, or “RNA”, thereby excluding 0.03% of all mutations recorded in MSK-CHORD.

Publicly available MSK-IMPACT data contains copy number profiles reflecting continuous copy number ratios per segment. We used labelSeg [46] with default parameters to normalise this data and annotate it with discrete copy number state levels. We defined per-gene amplification (“Amp”) events for samples where the entire gene body was covered by one or more amplified copy number states (low-level or high-level duplication, as determined by labelSeg). We defined deletion (“Del”) events for samples where at least a part of the gene body was in a deleted copy number state (low-level or high-level deletion, as determined by labelSeg).

We identified two structural variant (“SV”) events assayed by MSK-IMPACT which were of considerable frequency in cancer types included in MSK-CHORD: In prostate cancer, we defined *TMPRSS2-ERG* fusions (event “TMPRSS2::ERG (SV)”) as structural variants that were mapped to the *TMPRSS2* gene on one side of the rearrangement and to the *ERG* gene on the other, yielding a frequency of 21.7% in the considered primary tumour samples. In lung cancer, we defined *ALK* translocations (event “v::ALK (SV)”) as structural variants that were mapped to the *ALK* gene on either side of the rearrangement, not considering the rearrangement partner, yielding a frequency of 2.1% in the considered primary tumour samples.

We compiled one dataset on the presence and absence of genomic events for each of the five major cancer types included in MSK-CHORD to train one specific oMHN model for each type, listed in Table 1. Firstly, we restricted data to primary tumour samples from a given cancer type. As oMHN has runtime constraints based on the number of events it considers [41], we chose for each cancer type a subset of all possible events. Generally, we preferred inclusion of the most frequent events, but prioritised events which had testable evidence annotations in CIViC for the respective cancer type. For mutation events, we included all events with CIViC annotations per cancer type, plus 10 *−* 40 additional events based on frequency per cancer type. For amplification and deletion events, we included exactly one event per assayed chromosome, amounting to 23 such events per cancer type. Per chromosome, we chose the event with the highest frequency, unless another event had a relevant CIViC annotation. For any event, we required a minimal absolute incidence of 20 in the respective cancer type.

**Table 1.** Sample and event counts by cancer type.

|  | **Samples** |  | **Events** |  |  |  |  |
| **Cancer type** | **Primary tumour** | **Excluded** | **Total** | **Mut.** | **Amp.** | **Del.** | **SV** |
|---|---|---|---|---|---|---|---|
| Colorectal Cancer | 4016 | 19 | 62 | 29+10 | 9+3 | 7+4 | 0+0 |
| Breast Cancer | 2840 | 2 | 78 | 15+40 | 11+2 | 7+3 | 0+0 |
| Non-Small Cell Lung Cancer | 4887 | 8 | 80 | 31+25 | 8+3 | 10+2 | 1+0 |
| Pancreatic Cancer | 1971 | 1 | 69 | 9+37 | 7+2 | 10+4 | 0+0 |
| Prostate Cancer | 2122 | 6 | 78 | 14+40 | 7+3 | 9+4 | 0+1 |

“Excluded samples” denotes primary tumour samples excluded from oMHN training (but included in other analyses). Event subgroup entries are given as number selected by association with testable CIViC evidence items + number selected by frequency. Mut., mutations; Amp., amplifications; Del., deletions; SV, structural variants.

For oMHN cross-validation and training, we excluded a small percentage (0.05% *−* 0.47%) of samples which had more than 24 present events. These samples were re-included in simulation, risk score derivation and all other downstream analyses.

### oMHN cross-validation and training

To train the oMHN models, for each of the 5 cancer-type specific datasets, we first performed 5-fold cross-validation to infer a suitable regularisation parameter *λ* over a range of 11 steps centered around the recommendation of 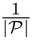 from [40]. We employed the SYM_SPARSE penalty function and chose *λ* for final oMHN model training based on the one-standard-error rule [15, 41]. Detailed cross-validation and training results, including complete model parameters, are provided at https://github.com/spang-lab/genomic-risks.

For the bootstrapping analysis, we first bootstrapped each of the original five datasets 10 times, i.e., we randomly sampled the genomic profiles of the original dataset with replacement to obtain bootstrapped datasets of the respective original size. On each of the 50 bootstrapped datasets, we trained a new oMHN model from scratch, using the same training settings as for the main analysis, including the corresponding *λ* determined in the main cross-validation. Using these models, we derived risk scores analogous to the main analysis, including patients which were excluded from model training by bootstrapping.

### Identifying paired samples in AACR GENIE data

To match paired samples to MSK-CHORD patients, we first considered all patients which were represented in MSK-CHORD by a single primary tumour sample. Among these, we identified cases that were also represented in the American Association for Cancer Research Genomics, Evidence, Neoplasia, Information, Exchange (AACR GENIE) data release 20.0-public (accession number syn76285058) [27, 28] with the same primary tumour sample and at least one additional sample which was not published with MSK-CHORD. Further inclusion requirements were that both samples of a pair mapped to the same primary cancer type, that both were assayed with the MSK-IMPACT341 panel or a successor version, that the GENIE sample was reported at least 183 days after the MSK-CHORD sample, that the GENIE sample type was metastatic, and that both samples shared at least one genomic event plus at least 25% of the MSK-CHORD sample’s events were recovered in the GENIE sample. This yielded a total of 1,170 sample pairs from 990 patients. GENIE samples underwent the same genomic event definition procedure as used for the main analysis. There were a total of 79,865 events absent from the MSK-CHORD primary tumour genomic profiles for which event risks were subsequently analysed.

### Masking of likely subclonal mutation events on AACR GENIE data

We identified patients which contributed a primary tumour sample of the cancer types analysed herein to AACR GENIE data release 20.0-public (accession number syn76285058) [27, 28], but were entirely absent from MSK-CHORD (and therefore not included in oMHN training). We also required that these samples were analysed with the MSK-IMPACT341 panel or a successor version. If a patient contributed multiple such samples, we excluded all but one with the earliest report date, resulting in 7,751 primary tumour samples of unique patients. These samples first underwent the same genomic event definition and compilation procedure used for the main analysis. Next, for the masking step, we considered each mutation event in these samples which was in a copy-number neutral state, as determined by labelSeg [46]. Per sample, we then identified the highest Variant Allele Frequency (VAF) among these mutations as reference measurement for likely clonal mutations. We then considered each other mutation which was below half the reference VAF and also in a copy-number neutral state. We sorted these mutations ascendingly by VAF and successively masked them from the data until none was left or half of all original mutation events were masked, whichever came first. This resulted in the masking of 4,548 mutation events in 2,183 samples, from which we then generated likely clonal-only genomic profiles. From these profiles, we obtained risk scores using the respective cancer-type specific oMHN from the main analysis, for a total of 94,235 absent events (including the 4,548 masked events).

### Fitting logistic regression models on absent event outcomes

To test whether genomic risk scores were associated with gains of the respective absent event in related samples, we fit mixed-effects logistic regression models with continuous or discretised risk scores as main predictors of interest, and the gain status of the respective absent event (1 if gained or truly present but masked, 0 if not) as dependent variable. Continuous risk scores were scaled to units of 0.1, after centering at 0.5.

For both analysis arms, we included the cancer type of the primary tumour sample and tumour mutational burden (TMB, categorised as low (*<* 2 mutations/Mb), medium (2–16 mutations/Mb), or high (*>* 16 mutations/Mb), as per AACR GENIE convention [28]) as standard categorical covariates. For approach 1 (event gains in paired metastases), we further included the event’s class (mutation, amplification, deletion or structural variant) as standard categorical covariate. As standard continuous covariates, scaled to units of standard deviation, we included the proportion with which the event of interest was present in the primary tumour data (“base frequency” in Fig 2C) and years between both sample reports (only in approach 1). Importantly, both approaches used base frequency data from the original (unmasked) MSK-CHORD data, to avoid potential information leakage about the masking process in approach 2.

We further included as random effects (random intercepts) both the identity of the event (respective to cancer type, so that e.g., *TP53* mutations in breast cancer and *TP53* mutations in lung cancer were treated as separate events) and the identity of the patient. Regression models were fit with R’s `glmer()` function from the `lme4` package [47] (v1.1-37) with the bobyqa optimiser and otherwise default settings. We conducted supplementary analyses in which we changed several modeling choices (see Section 1 in S1 Text). All odds ratios from mixed-effects models reported herein are conditional estimates from mixed-effects models, i.e. contrasts holding the patient and event random intercepts fixed.

For the analysis with paired metastatic samples (approach 1), adjustment covariates contributed to the fit (see Fig 2C), led by event class (conditional OR 8.00 and 8.11 for amplifications and deletions) and base frequency (conditional OR per SD 1.51). Adjustment covariate coefficients were near-identical under the continuous-score model (median |Δ log OR| = 0.015, maximum 0.135). Random effects showed that baseline odds varied considerably between patients: for an estimated 95% of patients, they lay between 0.21 and 4.78 times those of the median patient (median odds ratio (MOR) 2.14, 95% CI 2.03 *−* 2.28). For events, baseline odds varied less, but still substantially (MOR 1.74, 95% CI 1.63 *−* 1.87).

For the analysis of subclonal mutations (approach 2), adjustment covariates behaved broadly similar to approach 1, except for TMB, whose high-burden conditional odds ratio was larger here (conditional OR 5.82). Adjustment covariate coefficients again agreed closely with the continuous-score model (median |Δ log OR| = 0.067, maximum 0.108). For this approach, baseline odds varied less between patients than for approach 1: for an estimated 95% of patients, they lay between 0.53 and 1.88 times those of the median patient (MOR 1.36, 95% CI 1.30 *−* 1.42). For events, baseline odds varied similarly to approach 1 (MOR 1.74, 95% CI 1.63 *−* 1.88).

As supplementary analysis, for both approaches, we fit logistic regression models on per-event subsets of the original analysis data, using continuous risk scores. In these subsets, datapoints did not cluster per event as in the primary analysis and only mildly per patient (median 1.2 risk-outcome pairs per patient for approach 1) so that we did not include random effects as used in the primary analysis. We did not include fixed effects for event class and event prevalence as they were constant within the analysed data subsets. All other fixed effects were included analogously to the original analysis. We restricted the analyses to events for which risk scores were sufficiently variable by requiring at least 5% of scores reached the high-risk threshold of 2*/*3. To ensure a minimum of statistical power, we further restricted fits to events where at least 50 patients contributed risk-outcome pairs and the rarer outcome class had at least 10 instances. Here, regression models were fit with R’s `glm()` function from the `stats` package, included in R v4.5.3 [48], using default settings. P-values reported for this analysis were derived through likelihood-ratio tests.

### Clinical data preparation

We investigated whether estimated genomic risks were associated with clinical outcomes in directions consistent with previously reported associations for the corresponding genomic alterations. To identify such associations systematically, we used the Clinical Interpretation of Variants in Cancer (CIViC) knowledgebase [30, 31]. CIViC curates published evidence on the clinical significance of genomic alterations in cancer. Individual evidence statements (EIDs) describe an association between a molecular profile and a clinical outcome in a specified cancer type, together with the supporting evidence and the reported direction of the association. We distinguished prognostic EIDs, which relate genomic alterations to clinical outcomes independently of a specific treatment, from predictive EIDs, which relate genomic alterations to treatment response.

We used these evidence statements to formulate hypotheses for evaluation in MSK-CHORD. Hereafter, we refer to the original CIViC records as evidence statements (EIDs) and to their corresponding testable associations as hypotheses. For prognostic hypotheses, we examined associations with overall survival after sequencing; for predictive hypotheses, we examined whether the association between treatment exposure and overall survival differed according to genomic event status and oMHN event risk.

To identify hypotheses that could be evaluated in MSK-CHORD, we mapped the cancer types, molecular profiles, and, where applicable, treatment definitions from CIViC to the corresponding variables in MSK-CHORD. We excluded evidence statements describing germline alterations, statements without a prognostic or predictive interpretation, and statements without a specified effect direction.

Cancer types and subtypes were mapped between CIViC and MSK-CHORD, preserving relevant distinctions, i.e., histological subtypes and *HER2/HR* receptor status in breast cancer. Molecular profiles were decomposed into gene-level components and matched using HGNC-approved symbols [45]. We included only variant specifications that could be represented by the genomic events included in the oMHN models. For example, a gene-level annotation such as “*KRAS* mutation” was eligible, whereas a variant-specific annotation such as “*KRAS* G12D” was not. When an EID referred to multiple alternative events in our oMHNs (e.g., mutations in *NRAS, BRAF* or *KRAS* ), we defined presence of the event as presence of any one or more components, and event risk for patients without any component as risk for any one of the components. For predictive hypotheses, we matched the treatments specified in CIViC EIDs to treatment records in MSK-CHORD, accounting for differences in drug naming where necessary.

Of 6,125 CIViC EIDs considered for mapping, 5,836 were excluded because their cancer types, genomic events, treatments, or molecular profile structures were not representable within MSK-CHORD. Mapping was successful for 289 evidence statements. A further 74 were excluded because the corresponding genomic event was not included in the relevant cancer-specific oMHN model. The remaining 215 EIDs, comprising 23 prognostic and 192 predictive hypotheses, underwent clinical data preparation and eligibility screening.

For each of the 215 hypotheses obtained through CIViC mapping, we constructed a corresponding clinical cohort from MSK-CHORD. Patients were selected according to the cancer type and, where applicable, subtype specified in the original EID. We included patients with a single primary tumour sample and complete information on age, sex, disease stage, and treatment history. We excluded patients whose tumour sample had been collected more than 364 days before the sequencing report date. We defined the sequencing report date as the start of follow-up (day 0). Overall survival was measured from this date until death or last recorded contact, with patients who had not died censored at their last contact date.

To ensure sufficient outcome information for Cox regression, we screened each cohort according to predefined eligibility criteria. For prognostic hypotheses, we required at least five deaths in each of the three genomic event status categories (event present, oMHN high-risk, and oMHN normal-risk). For predictive hypotheses, we required at least five deaths in each combination of genomic event status category and treatment exposure status. Across all hypotheses, we additionally required at least five deaths in each category of every categorical adjustment covariate and at least ten deaths per model variable overall [49].

Of the 215 candidate hypotheses, 50 met these criteria, comprising 20 prognostic and 30 predictive hypotheses. Of the 165 excluded hypotheses, 156 predictive hypotheses had insufficient deaths during treated person-time, six had insufficient deaths during untreated person-time, and three prognostic hypotheses had insufficient deaths in the high-risk group.

### Survival analysis

We evaluated associations between oMHN genomic event/risk status and overall survival using Cox proportional hazards regression. For each hypothesis, we fitted two models differing in their representation of genomic event risk. The categorical model distinguished three groups: patients with the event, patients without the event but with high oMHN risk, and patients without the event and with normal oMHN risk. The latter served as the reference group. The continuous model was restricted to patients without the event and included the oMHN risk score as a continuous variable, scaled to estimate hazard ratios per 0.1 increase, after centering at 0.5.

For prognostic hypotheses, we assessed the association between genomic risk and overall survival directly. The categorical model estimated hazard ratios for event-present and high-risk patients relative to normal-risk patients, while the continuous model estimated the association between risk score and survival among patients without the event. We compared the directions of these associations with those implied by the corresponding CIViC EID.

For predictive hypotheses, we additionally included treatment exposure and its interaction with genomic event presence or oMHN risk. Treatment was modelled as a time-dependent covariate, with patients considered unexposed until the first recorded administration of the treatment specified in the corresponding CIViC EID and exposed thereafter [34, 35]. Patients who had received the specified treatment before day 0 were excluded. For EIDs specifying alternative treatments (CIViC’s “Substitute” category), exposure began upon administration of any eligible agent. For combination treatments, exposure required simultaneous administration of all specified agents; however, none of these hypotheses met the eligibility criteria for regression analysis.

In the categorical predictive model, we included interaction terms between treatment exposure and genomic event risk category (event present, oMHN high-risk, and oMHN normal-risk). The resulting interaction hazard ratios quantified how the association between treatment exposure and survival differed in event-present or high-risk patients relative to normal-risk patients. In the continuous predictive model, we instead included an interaction between treatment exposure and the continuous risk score, estimating the corresponding difference per 0.1 increase in genomic event risk among patients without the event. Because treatment allocation was observational, these interaction estimates were interpreted as associations rather than causal treatment effects.

All models were adjusted for age, sex, disease stage at diagnosis, TMB, and the number of distinct treatment agents received before day 0. Age and the number of prior treatment agents were modelled continuously. Disease stage was summarised as localised, regional, or distant. TMB was categorised as low (*<* 2 mutations/Mb), medium (2–16 mutations/Mb), or high (*>* 16 mutations/Mb) for colorectal and lung cancer, as per AACR GENIE convention [28]. For breast, pancreatic and prostate cancer, the medium and high TMB categories were combined. For breast and prostate cancer, sex was omitted as a covariate. Across all models, the reference categories were female for sex, localised for stage, and low for TMB.

We fitted all models using the `coxph()` function from the R `survival` package (version 3.7-0) [50]. All models converged without warnings. We assessed the proportional hazards assumption using scaled Schoenfeld residuals. At an unadjusted significance threshold of 0.05, departures from proportional hazards were detected for the event-presence coefficient in 15 of 50 models, the high-risk coefficient in 18 of 50 models, and the continuous risk-score coefficient in 20 of 50 models. The global proportional hazards test was significant in 43 of 50 categorical models and 44 of 50 continuous models. We therefore interpreted hazard ratios as average associations over the observed follow-up period rather than constant effects over time [51].

To account for multiple testing, we applied the Benjamini-Hochberg procedure separately to three families of 50 tests each: event presence versus normal-risk, high-risk versus normal-risk, and continuous risk score among patients without the event. For prognostic hypotheses, these tests evaluated the corresponding main-effect coefficients; for predictive hypotheses, they evaluated the interactions with treatment exposure. We controlled the false discovery rate at 5% and reported adjusted p-values (i.e., q-values). Other regression coefficients were reported descriptively with 95% confidence intervals and were not included in the multiple-testing correction.

## Supporting information

**S1 Text. Supplementary results**. Supplementary results for event gain and clinical outcome analyses

## Acknowledgments

We thank Christian Kohler for valuable and continued IT support. We further thank Stefan Vocht and Michael Bonart for past maintenance of the `mhn` python package.

## Notes

### Competing Interest Statement

The authors have declared no competing interest.

## References

1. Bayle A, Bonastre J, Chaltiel D, Latino N, Rouleau E, Peters S, et al. ESMO study on the availability and accessibility of biomolecular technologies in oncology in Europe. Ann Oncol. 2023;34(10):934–45. doi:10.1016/j.annonc.2023.06.011.

2. Drake TM, Knight SR, Harrison EM, Søreide K. Global inequities in precision medicine and molecular cancer research. Front Oncol. 2018;8:346. doi:10.3389/fonc.2018.00346.

3. Nowell PC. The clonal evolution of tumor cell populations. Science. 1976;194(4260):23–8. doi:10.1126/science.959840.

4. Gerstung M, Jolly C, Leshchiner I, Dentro SC, Gonzalez S, Rosebrock D, et al. The evolutionary history of 2,658 cancers. Nature. 2020;578(7793):122–8. doi:10.1038/s41586-019-1907-7.

5. Frankell AM, Dietzen M, Al Bakir M, Lim EL, Karasaki T, Ward S, et al. The evolution of lung cancer and impact of subclonal selection in TRACERx. Nature. 2023;616(7957):525–33. doi:10.1038/s41586-023-05783-5.

6. Park JJ, Chu A, Li J, Ali A, McKay RR, Hwang C, et al. Repeat next-generation sequencing testing on progression in men with metastatic prostate cancer can identify new actionable alterations. JCO Precis Oncol. 2024;8:e2300567. doi:10.1200/PO.23.00567.

7. Hsiehchen D, Bucheit L, Yang D, Beg MS, Lim M, Lee SS, et al. Genetic features and therapeutic relevance of emergent circulating tumor DNA alterations in refractory non-colorectal gastrointestinal cancers. Nat Commun. 2022;13(1):7477. doi:10.1038/s41467-022-35144-1.

8. Lipinski KA, Barber LJ, Davies MN, Ashenden M, Sottoriva A, Gerlinger M. Cancer evolution and the limits of predictability in precision cancer medicine. Trends Cancer. 2016;2(1):49–63. doi:10.1016/j.trecan.2015.11.003.

9. Martínez-Jiménez F, Muiños F, Sentís I, Deu-Pons J, Reyes-Salazar I, Arnedo-Pac C, et al. A compendium of mutational cancer driver genes. Nat Rev Cancer. 2020;20(10):555–72. doi:10.1038/s41568-020-0290-x.

10. Mina M, Iyer A, Ciriello G. Epistasis and evolutionary dependencies in human cancers. Curr Opin Genet Dev. 2022;77:101989. doi:10.1016/j.gde.2022.101989.

11. Iranzo J, Gruenhagen G, Calle-Espinosa J, Koonin EV. Pervasive conditional selection of driver mutations and modular epistasis networks in cancer. Cell Rep. 2022;40(8):111272. doi:10.1016/j.celrep.2022.111272.

12. Diaz-Uriarte R, Johnston IG. A picture guide to cancer progression and evolutionary accumulation models: systematic critique, plausible interpretations, and alternative uses. IEEE Access. 2025;13:62306–40. doi:10.1109/ACCESS.2025.3558392.

13. Beerenwinkel N, Schwarz RF, Gerstung M, Markowetz F. Cancer evolution: mathematical models and computational inference. Syst Biol. 2015;64(1):e1–e25. doi:10.1093/sysbio/syu081.

14. Diaz-Uriarte R, Herrera-Nieto P. EvAM-Tools: tools for evolutionary accumulation and cancer progression models. Bioinformatics. 2022;38(24):5457–9. doi:10.1093/bioinformatics/btac710.

15. Schill R, Klever M, Loesch A, Hu YL, Vocht S, Rupp K, et al. Overcoming observation bias for cancer progression modeling. In: Ma J, editor. Research in Computational Molecular Biology. RECOMB 2024. vol. 14758 of Lecture Notes in Computer Science. Cham: Springer Nature Switzerland; 2024. p. 217–34. doi:10.1007/978-1-0716-3989-414.

16. Rupp K, Loesch A, Hu YL, Nie C, Schill R, Klever M, et al. Modeling metastatic progression from cross-sectional cancer genomics data. Bioinformatics. 2024;40(Suppl 1):i140–50. doi:10.1093/bioinformatics/btae250.

17. Diaz-Uriarte R, Vasallo C. Every which way? On predicting tumor evolution using cancer progression models. PLoS Comput Biol. 2019;15(8):e1007246. doi:10.1371/journal.pcbi.1007246.

18. Hosseini SR, Diaz-Uriarte R, Markowetz F, Beerenwinkel N. Estimating the predictability of cancer evolution. Bioinformatics. 2019;35(14):i389–97. doi:10.1093/bioinformatics/btz332.

19. Diaz-Colunga J, Diaz-Uriarte R. Conditional prediction of consecutive tumor evolution using cancer progression models: What genotype comes next? PLoS Comput Biol. 2021;17(12):e1009055. doi:10.1371/journal.pcbi.1009055.

20. Jee J, Fong C, Pichotta K, Tran TN, Luthra A, Waters M, et al. Automated real-world data integration improves cancer outcome prediction. Nature. 2024;636(8043):728–36. doi:10.1038/s41586-024-08167-5.

21. Sondka Z, Bamford S, Cole CG, Ward SA, Dunham I, Forbes SA. The COSMIC Cancer Gene Census: describing genetic dysfunction across all human cancers. Nat Rev Cancer. 2018;18(11):696–705. doi:10.1038/s41568-018-0060-1.

22. Liu R, Rizzo S, Wang L, Chaudhary N, Maund S, Garmhausen MR, et al. Characterizing mutation-treatment effects using clinico-genomics data of 78,287 patients with 20 types of cancers. Nat Commun. 2024;15(1):10884. doi:10.1038/s41467-024-55251-5.

23. Vogelstein B, Papadopoulos N, Velculescu VE, Zhou S, Diaz LA, Kinzler KW. Cancer genome landscapes. Science. 2013;339(6127):1546–58. doi:10.1126/science.1235122.

24. Mina M, Iyer A, Tavernari D, Raynaud F, Ciriello G. Discovering functional evolutionary dependencies in human cancers. Nat Genet. 2020;52(11):1198–207. doi:10.1038/s41588-020-0703-5.

25. Wohlhieter CA, Richards AL, Uddin F, Hulton CH, Quintanal-Villalonga À, Martin A, et al. Concurrent mutations in STK11 and KEAP1 promote ferroptosis protection and SCD1 dependence in lung cancer. Cell Rep. 2020;33(9):108444. doi:10.1016/j.celrep.2020.108444.

26. Boeschen M, Kuhn CK, Wirtz H, Seyfarth HJ, Frille A, Lordick F, et al. Comparative bioinformatic analysis of KRAS, STK11 and KEAP1 (co-)mutations in non-small cell lung cancer with a special focus on KRAS G12C. Lung Cancer. 2023;184:107361. doi:10.1016/j.lungcan.2023.107361.

27. AACR Project GENIE Consortium. AACR Project GENIE: powering precision medicine through an international consortium. Cancer Discov. 2017;7(8):818–31. doi:10.1158/2159-8290.CD-17-0151.

28. AACR Project GENIE Consortium. AACR Project GENIE release 20.0-public [Dataset]. Synapse; 2026. doi:10.7303/syn76285058.

29. Dentro SC, Wedge DC, Van Loo P. Principles of reconstructing the subclonal architecture of cancers. Cold Spring Harb Perspect Med. 2017;7(8):a026625. doi:10.1101/cshperspect.a026625.

30. Griffith M, Spies NC, Krysiak K, McMichael JF, Coffman AC, Danos AM, et al. CIViC is a community knowledgebase for expert crowdsourcing the clinical interpretation of variants in cancer. Nat Genet. 2017;49(2):170–4. doi:10.1038/ng.3774.

31. Krysiak K, Danos AM, Saliba J, McMichael JF, Coffman AC, Kiwala S, et al. CIViCdb 2022: evolution of an open-access cancer variant interpretation knowledgebase. Nucleic Acids Res. 2023;51(D1):D1230–41. doi:10.1093/nar/gkac979.

32. Iacobuzio-Donahue CA, Fu B, Yachida S, Luo M, Abe H, Henderson CM, et al. DPC4 gene status of the primary carcinoma correlates with patterns of failure in patients with pancreatic cancer. J Clin Oncol. 2009;27(11):1806–13. doi:10.1200/JCO.2008.17.7188.

33. Gu Z, Eils R, Schlesner M. Complex heatmaps reveal patterns and correlations in multidimensional genomic data. Bioinformatics. 2016;32(18):2847–9. doi:10.1093/bioinformatics/btw313.

34. Valero C, Lee M, Hoen D, Wang J, Nadeem Z, Patel N, et al. The association between tumor mutational burden and prognosis is dependent on treatment context. Nat Genet. 2021;53(1):11–5. doi:10.1038/s41588-020-00752-4.

35. Fisher LD, Lin DY. Time-dependent covariates in the Cox proportional-hazards regression model. Annu Rev Public Health. 1999;20(1):145–57. doi:10.1146/annurev.publhealth.20.1.145.

36. Dean JL, Thangavel C, McClendon AK, Reed CA, Knudsen ES. Therapeutic CDK4/6 inhibition in breast cancer: key mechanisms of response and failure. Oncogene. 2010;29(28):4018–32. doi:10.1038/onc.2010.154.

37. Diaz-Uriarte R, Ríos-Arroyo Í, Johnston IG. A structural causal framework for interventions on evolutionary accumulation models [Preprint]. arXiv:2606.12597; 2026. Available from: https://arxiv.org/abs/2606.12597. doi:10.48550/arXiv.2606.12597.

38. Sun R, Nikolakopoulos AN. Elements and evolutionary determinants of genomic divergence between paired primary and metastatic tumors. PLoS Comput Biol. 2021;17(3):e1008838. doi:10.1371/journal.pcbi.1008838.

39. Birkbak NJ, McGranahan N. Cancer genome evolutionary trajectories in metastasis. Cancer Cell. 2020;37(1):8–19. doi:10.1016/j.ccell.2019.12.004.

40. Schill R, Solbrig S, Wettig T, Spang R. Modelling cancer progression using Mutual Hazard Networks. Bioinformatics. 2020;36(1):241–9. doi:10.1093/bioinformatics/btz513.

41. Vocht S, Hu YL, Lösch A, Rupp K, Wettig T, Grasedyck L, et al. mhn: a Python package for analyzing cancer progression with Mutual Hazard Networks. Bioinform Adv. 2025;6(1):vbaf283. doi:10.1093/bioadv/vbaf283.

42. Gillespie DT. Exact stochastic simulation of coupled chemical reactions. J Phys Chem. 1977;81(25):2340–61. doi:10.1021/j100540a008.

43. Cerami E, Gao J, Dogrusoz U, Gross BE, Sumer SO, Aksoy BA, et al. The cBio cancer genomics portal: an open platform for exploring multidimensional cancer genomics data. Cancer Discov. 2012;2(5):401–4. doi:10.1158/2159-8290.CD-12-0095.

44. Cheng DT, Mitchell TN, Zehir A, Shah RH, Benayed R, Syed A, et al. Memorial Sloan Kettering-Integrated Mutation Profiling of Actionable Cancer Targets (MSK-IMPACT): a hybridization capture-based next-generation sequencing clinical assay for solid tumor molecular oncology. J Mol Diagn. 2015;17(3):251–64. doi:10.1016/j.jmoldx.2014.12.006.

45. Seal RL, Braschi B, Gray K, McClay J, Tweedie S, Bruford EA. Genenames.org: the HGNC and PGNC resources in 2026. Nucleic Acids Res. 2026;54(D1):D1098–107. doi:10.1093/nar/gkaf1229.

46. Zhao H, Baudis M. labelSeg: segment annotation for tumor copy number alteration profiles. Brief Bioinform. 2024;25(2):bbad541. doi:10.1093/bib/bbad541.

47. Bates D, Mächler M, Bolker B, Walker S. Fitting linear mixed-effects models using lme4. J Stat Softw. 2015;67(1):1–48. doi:10.18637/jss.v067.i01.

48. R Core Team. R: a language and environment for statistical computing. Vienna, Austria: R Foundation for Statistical Computing; 2026. Available from: https://www.R-project.org/.

49. Peduzzi P, Concato J, Kemper E, Holford TR, Feinstein AR. A simulation study of the number of events per variable in logistic regression analysis. J Clin Epidemiol. 1996;49(12):1373–9. doi:10.1016/S0895-4356(96)00236-3.

50. Therneau TM. A package for survival analysis in R; 2026. R package version 3.8-12. Available from: https://CRAN.R-project.org/package=survival.

51. Stensrud MJ, Hernán MA. Why test for proportional hazards? JAMA. 2020;323(14):1401–2. doi:10.1001/jama.2020.1267.

